# A global infant gut metagenomic resource identifies factors shaping the early-life microbiota

**DOI:** 10.64898/2026.12.03.771094

**Authors:** Connor Tiffany, Alex V. Carr, Ceylan Tanes, Sean M. Gibbons, Joseph P. Zackular

## Abstract

The gut microbiota is a key driver of development during early life, but the rules shaping microbial colonization and succession during this critical window are not well established. To address this knowledge gap, we created a database of healthy human infant gut metagenomic data from 12 countries, termed metaGLOBES, with metadata on age, diet, and host environment. Using metaGLOBES, we identified healthcare access and quality, a proxy variable for the host’s environment, as the best predictor of community structure and function. metaGLOBES determined that pathogen colonization is common in infants; however, bacterial pathogen prevalence differed across populations. Computational modeling revealed distinct predicted gut metabolic environments across populations, but *in silico* invasion assays suggested uniform susceptibility to pathogen colonization, implying that differential pathogen prevalence could be explained by exposure. This work provides a vital resource for infant microbiota research and demonstrates the host’s environment shapes the early life gut microbiome.

## Introduction

The gut microbiota is a key driver of health and development during early life, a critical window that has long-term consequences extending into adulthood^1^. Following birth, the infant is rapidly colonized with a rich community of microorganisms, including commensals that play a key role in education of host metabolism and immunity^1–4^. Perturbations to the microbiota in early life are linked to numerous health conditions including allergic diseases^5–7^, obesity^8^, and infection^9^. Several factors influence colonization, microbial succession, and the rapid longitudinal changes in this ecosystem including delivery mode, breastfeeding, gestational age, and antibiotic use^10–12^. However, the rules governing early life succession from infancy to early childhood and the impact of environmental exposure and perturbation on long-term host-microbiome interactions are unresolved. Asymptomatic colonization with pathogens occurs in infancy but emerging data suggests these events may not be immunologically silent^13^, compounding an already complex system of host-microbiota interactions. Increasing our understanding of the early life microbiota has immense therapeutic potential by ensuring healthy maturation of the infant host.

Human microbiome sequencing data are the foundation of research towards understanding succession in early-life; however, many studies are heavily biased towards the first year of life, even though immunity and metabolism continually mature according to microbial cues through early childhood^14^. Additionally, most studies focus on subjects from wealthy countries, limiting their utility due to bias^15^. Recent studies have attempted to circumvent these problems by performing meta-analyses including infants from multiple lifestyles and age cohorts. Although these studies made meaningful contributions towards understanding taxonomic progression of the microbiota across populations^16,17^, they are constrained by the technical limitations of marker gene sequencing and the absence of important metadata including health status and dietary intake. Thus, there is a need to create publicly accessible databases of shotgun metagenomic data that have increased taxonomic resolution, functional profiles, and detailed metadata.

Here we present metaGLOBES, a comprehensive database of infant gut metagenomic data from diverse populations. We used metaGLOBES to uncover factors that shape the developing microbiome at the infant-early childhood interface, and identified healthcare access and quality, a proxy variable for the host’s environment, as the strongest determinant of community composition and functional capacity. metaGLOBES also identified different pathogen colonization patterns across populations; however, computational modeling predicted equivalent pathogen susceptibility across infants, implicating environmental exposure as the key driver of pathogen colonization.

## Results

### metaGLOBES: a global resource for understanding the microbiome at the transition from infancy to early childhood

To address the gaps in early-life microbiota research, we created an archive of healthy infant gut microbiome data that we termed metagenomic landscape of baby enteric systems (metaGLOBES) (fig 1a) and used this database to improve our understanding of factors that shape succession during the infant-early childhood interface. metaGLOBES is comprised of 1245 samples from 12 countries (fig 1b, 1d) and contains datasets of quantified dietary intake, community composition, functional profiling, and microbial community-scale metabolic models (fig 1c). We developed an R package that is publicly available on Github to facilitate access to and use of metaGLOBES. New samples will be continually integrated into the database as they become available.

**Figure 1.**
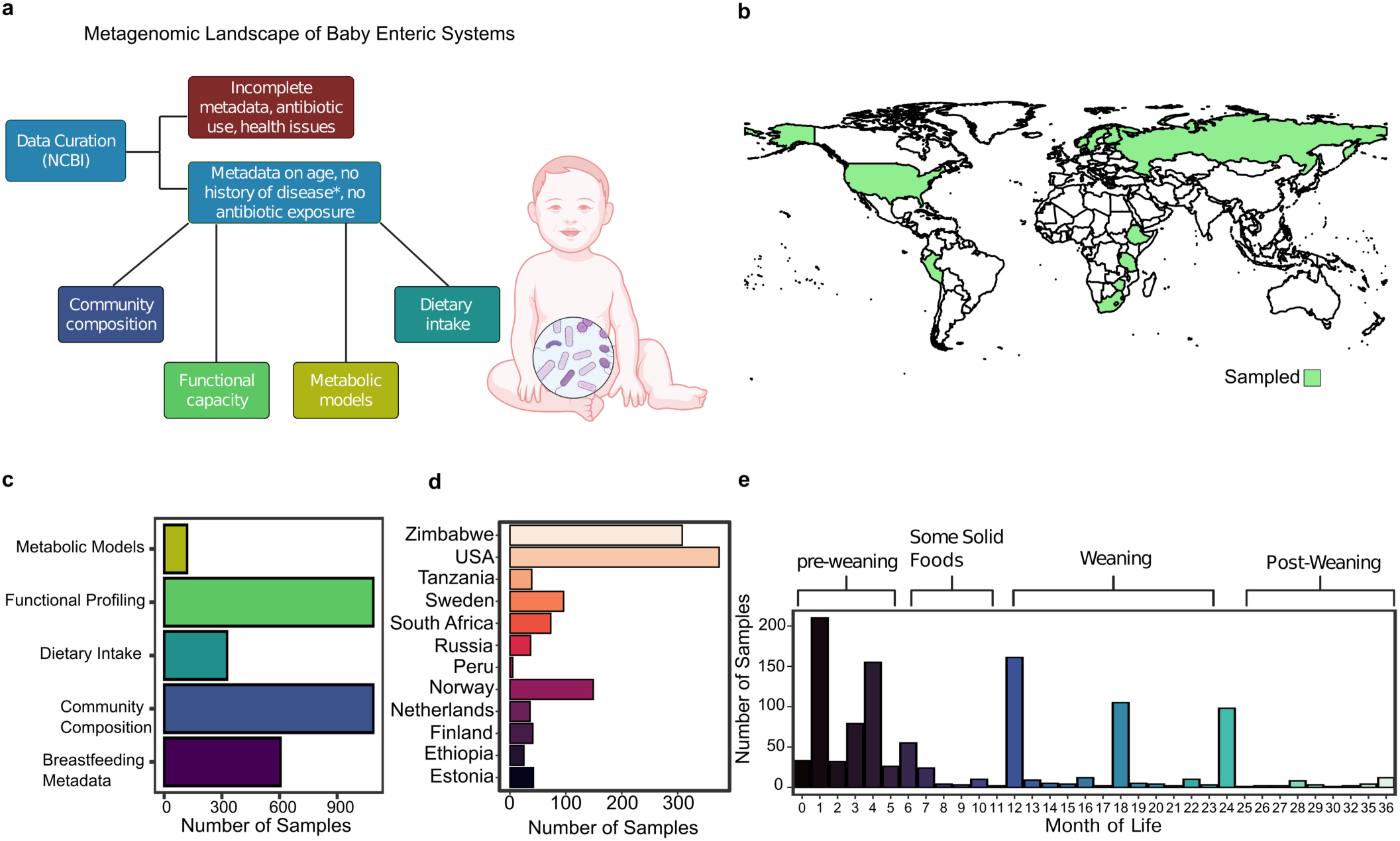
Description of metaGLOBES, a global archive of healthy infant gut metagenomic data. (a) Flow chart detailing data curation, processing, and data types present in the database. (b) Map showing sampled countries in the database. Countries shaded green are represented in the database. (c) Bar chart showing sample sizes of each data set in metaGLOBES, metabolic models n = 118, functional profiling n = 1225, dietary intake n = 170, community composition n = 1225, breastfeeding metadata n = 374. (d) Bar chart displaying number of samples from each country. Zimbabwe n = 325, USA n = 374, Tanzania n = 39, Sweden n = 96, South Africa n = 73, Russia n = 38,Peru n = 5, Finland n = 42, Ethiopia = 25, Estonia n = 42, Norway n = 149, Netherlands n = 36. (e) Bar chart showing sample sizes for each month of life represented in the database. Pre-weaning n = 577, some solid foods n = 184, weaning n = 429, Post-Weaning n = 35.

Age, dietary intake, and lifestyle affect microbiota succession in healthy humans^10,16,18,19^, therefore, we created variables representing age, diet, and the host’s environment to incorporate into metaGLOBES metadata with the end goal of modeling gut microbiota variation at the infancy-early childhood interface (Fig 2a). The meaning of age and diet are unambiguous; however, environment has multiple definitions. Here, we define environment as factors that affect the microbial species pool accessible to the host, encompassing the built environment, drinking water, flora and fauna, and other humans. Prior studies used lifestyle as a proxy variable for environment^16,17^, which is a broad variable derived from gross domestic product. We wanted a more granular proxy variable that matched our definition of host environment.

**Figure 2.**
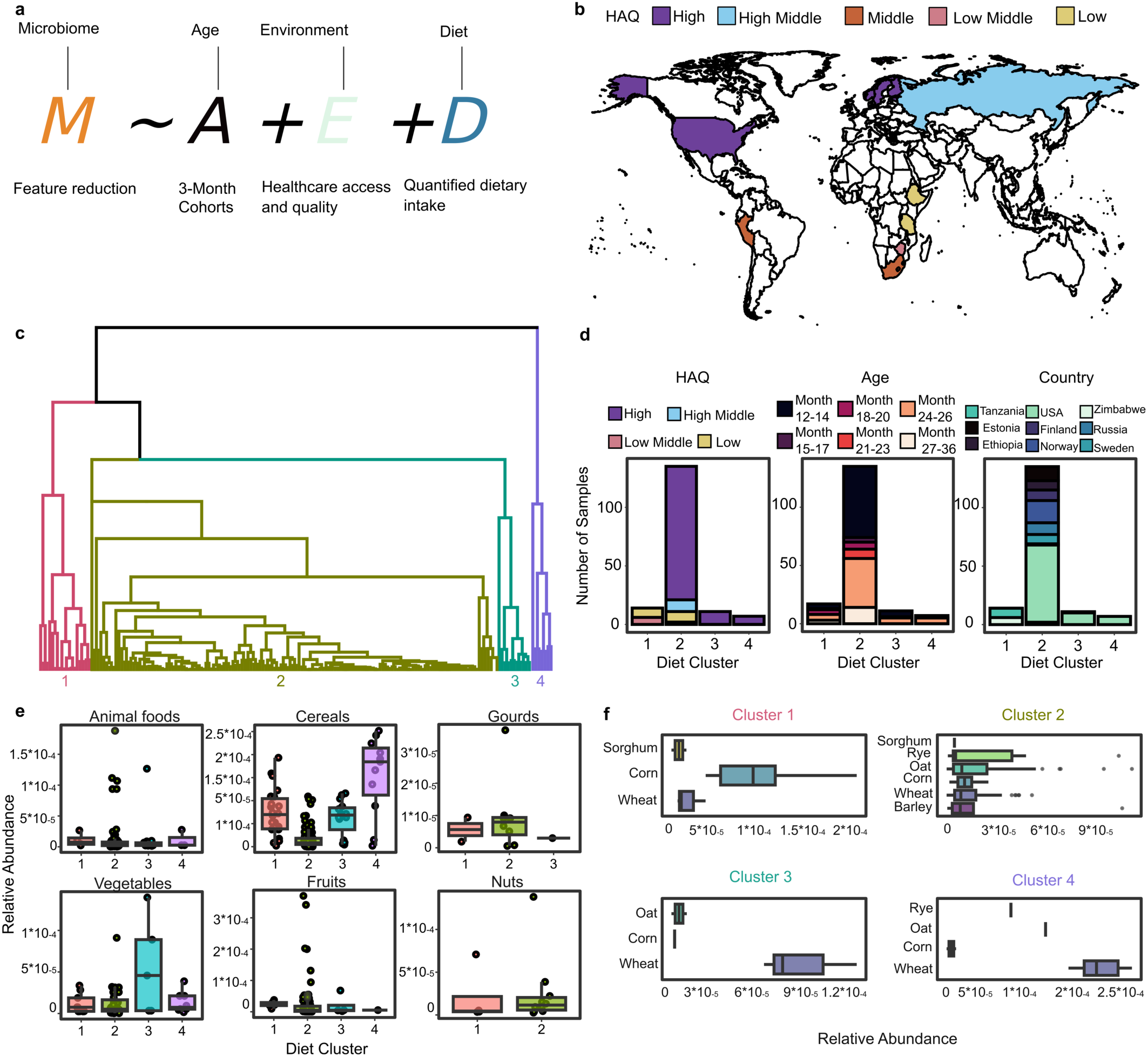
Construction of key variables to determine factors that shape the gut microbiome in infants aged 1-3 years. (a) Graphic representing the statistical framework used to compare how effective age, environment, and diet are at predicting microbiota variation in healthy infants. (b) A map with sampled countries colored by healthcare access and quality of infants in represented datasets, derived from the global burden of disease studies sociodemographic index. High HAQ n = 739, high middle HAQ n = 38, middle HAQ n = 78, low middle HAQ n = 325, low HAQ n = 64. (c) A dendrogram derived from hierarchical clustering of food abundances calculated by MEDI. K = 4 was chosen following silhouette analysis. Sample sizes for each cluster are as follows: cluster 1 n = 17, cluster 2 n = 135, cluster 3 n = 11, cluster 4 n = 7. (d) Bar Charts showing samples presented in each diet cluster organized by HAQ, Age bin, and Country. (e) Box and whisker plots showing relative abundances of prominent food groups by diet cluster. (f) Box and whisker plots showing relative abundances of cereals in each diet cluster.

Accordingly, we used healthcare access and quality (HAQ). HAQ groups were derived from the global burdens of disease study^20^ socio-demographic index, which strongly correlates with features that comprise our definition of environment including zoonotic exposure, access to potable water, access to healthcare, and healthcare infrastructure (fig 2b). Another advantage of using HAQ is that values are assigned below the level of nation states, enabling us to account for differences between rural and urban populations within countries. For age, we grouped infants according to month of life. Prior research has shown that machine learning classifiers trained on taxonomic abundances can predict infant age within a 3-month window^21^, so we created cohorts spanning 3 months, except for a final cohort that spans months 27-36 because of limited sample sizes. For diet, we used metagenomic estimate of dietary intake (MEDI) to generate food read counts from metagenomic data^22^.

### metaGLOBES reveals global variation across infant diets

Diet data generated from MEDI are comprised of many foods. To simplify this data and create a variable for our model (fig 2a), we employed a machine learning approach to group infants by diet similarity. Hierarchical clustering performed on relative abundances of the ten most consumed foods across 170 subjects at the infancy-early childhood interface produced 4 distinct clusters (fig 2c). The largest of these, cluster 2, was predominantly composed of infants from High and High Middle HAQ cohorts (fig 2d), except for low HAQ infants from Ethiopia. Interestingly, cluster 1 was entirely comprised of infants from Zimbabwe and Tanzania (fig 2e), which have similar food cultures^23,24^. Importantly, clusters 1,2, and 3 contained samples from multiple HAQ groups and age cohorts, allowing us to create a balanced variable.

Infants in cluster 2 consumed the greatest diversity of foods, including citrus fruits, berries, tropical fruits, and beans (extended data fig 1). This result was consistent with public health data that established infants from wealthier countries have a more diverse diet^25^. Cereal consumption and cereal variety were the most important features delineating diet clusters (fig 2e, 2f). Cluster 2 consumed the widest variety of cereals and had the lowest total cereal intake, while clusters 1,3, and 4 had higher cereal intake and less cereal variety (fig 2e, 2f). Clusters 3 and 4 were wheat dominant, whereas cluster 1 was corn dominant. This is supported by data demonstrating maize porridge is the most common solid food given to infants in Zimbabwe and Tanzania^24^. These results are in accordance with prevailing data on feeding practices in early-life and demonstrate that cereal intake best captures global variation in infant diets. Our analysis successfully grouped subjects according to diet and produced a robust variable to incorporate into our model on gut microbiome variation (fig 2a).

### Healthcare access and quality is a robust predictor of infant microbiota variation

To generate the microbiota variable for our statistical framework (fig 2a) and compare taxonomic variation across HAQ groups, diet clusters, and age cohorts, principal component analysis (PCA) was performed on metaGLOBES community composition dataset. Previous studies hypothesized that differences in the gut microbiotas between industrialized and non-industrialized populations partly resulted from contrasting diets^26–28^. Nevertheless, healthcare access and quality showed improved clustering and separation in our ordination plot over diet or age (fig 3a, extended data fig 2a, 2b), implying that HAQ is a better predictor of gut microbiota taxonomic variation at the infancy-early childhood interface. Low HAQ infants grouped tightly. In contrast, other HAQ groups overlapped and had broader grouping resulting from higher intragroup variance. We then implemented our statistical framework (fig 2a) by performing two generalized linear models, using PC1 and PC2 as the response variables. HAQ had the largest explained mean sum of squares (fig 3b) signaling that HAQ explained the most variation in our model. Moreover, HAQ groups had larger coefficient magnitudes than age cohorts or diet clusters, and low HAQ had the largest coefficient magnitude (fig 3c), indicating that HAQ was the strongest predictor of taxonomic variance in our model. This result implies that host environment is a major factor shaping gut microbiota community composition at the infancy-early childhood interface.

**Figure 3.**
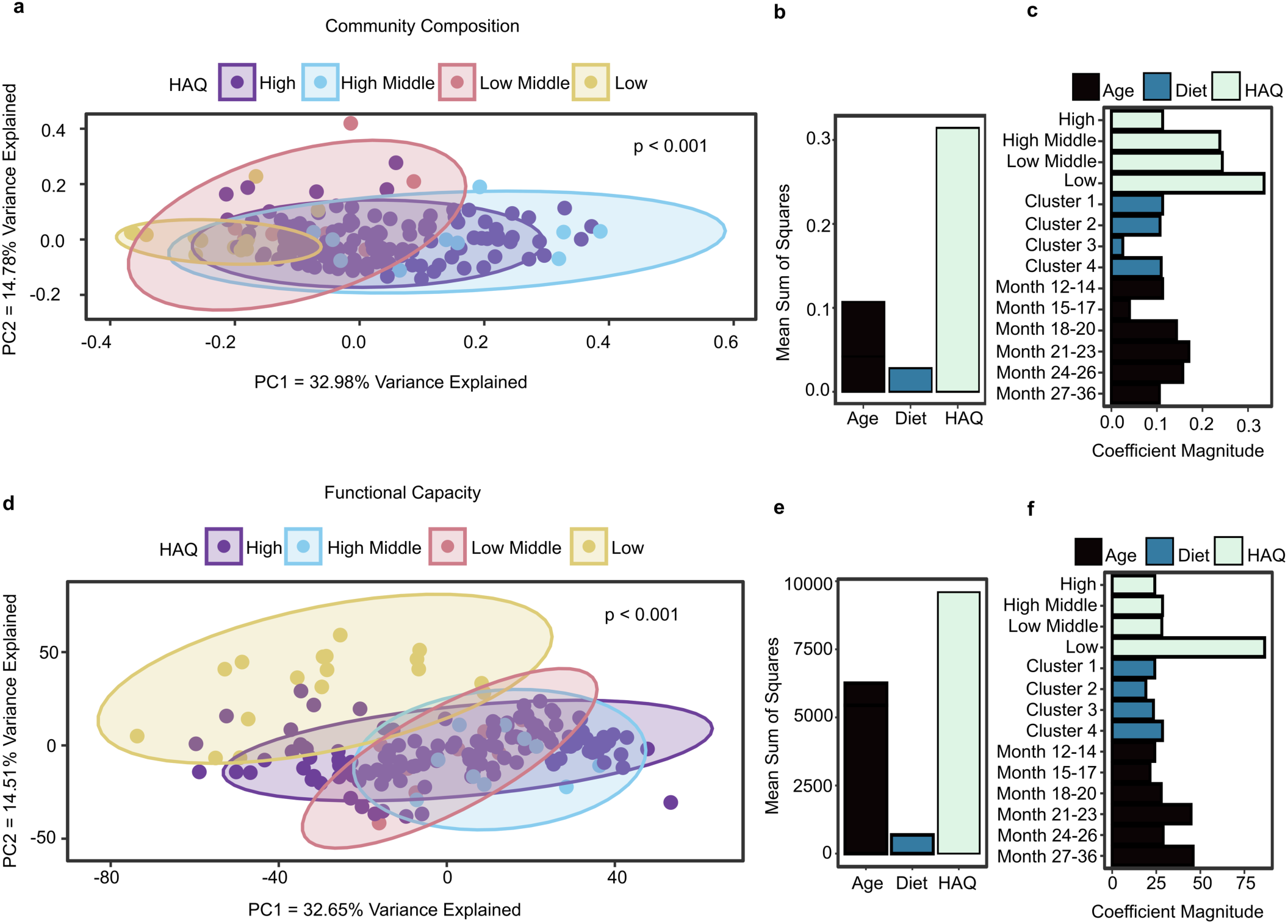
Healthcare access and quality is a robust predictor of microbiota variation in infants aged 1-3 years. (a) Principal component analysis of taxonomic read counts of infants aged 1-3, n= 170. Points and ellipses are colored by healthcare access and quality. p = 6.75*10^−13^ for PC1 and p = 0.003 for PC2 derived from a generalized linear model using the framework shown in Fig 2 a. (b) Bar charts showing the explained mean sum of squares for each predictor variable in the community composition model. (c) Bar charts of coefficient magnitudes across different factor levels within the generalized linear model. Coefficient magnitudes for models run on PC1 and PC2 were summed to derive total coefficient magnitude. (d) Principal component analysis of identified bacterial gene pathway read counts summed across taxa of infants aged 1-3, n= 170. Points and ellipses are colored by healthcare access and quality. p = 5.46*10^−7^ for PC1 and p = 3.27*10^−18^ for PC2 derived from a generalized linear model using the framework shown in Fig 2 a. (e) Bar charts showing the explained mean sum of squares for each predictor variable in the functional capacity model. (f) Bar charts of coefficient magnitudes across different factor levels within the generalized linear model where the response variable was principal component summed gene pathway read counts. Coefficient magnitudes for models run on PC1 and PC2 were summed to derive total coefficient magnitude. High HAQ n = 132, high middle HAQ n = 10, low middle HAQ n = 8, low HAQ n = 17.

We next asked how geography, diet, and age shape the functional potential of the infant gut microbiome. PCA was performed on metaGLOBES functional profiling dataset. Comparable to community composition, we observed more group separation according to HAQ than diet or age (fig 3d, extended data fig 2c 2d), with low HAQ infants grouping separately from infants in other HAQ groups (fig 3c). We then repeated our model (fig 2a.) using principal components from the functional profiling data (fig 3d). HAQ had the largest explained mean sum of squares, demonstrating that host environment best explained differences in functional capacity between infants (fig 3e). High HAQ, high middle HAQ, and low middle HAQ groups had coefficient magnitudes equivalent to diet clusters and age cohorts; however, low HAQ had a much higher coefficient magnitude than all other variables (fig 3f). These results further suggest that host environment shapes functional capacity of the microbiota in early life, and that origin in a low HAQ environment has the largest impact on an infant microbiome.

In our model, diet and age were weaker predictors of early life gut microbiome variation in comparison to HAQ. Despite diet similarity between infants from Zimbabwe and Tanzania (fig 2c, 2e), Tanzanian infant gut microbiomes grouped more closely with infants from Ethiopia (fig 3a, 3d), suggesting that exposure to microbes in the host environment drives gut microbiota succession more than diet at the infancy-early childhood interface. Accordingly, we reasoned that HAQ is a stronger driver of taxonomic representation within the early life microbiome compared to diet or age. To explore differential taxonomic abundance, we subset the metaGLOBES community composition dataset to the 7 most abundant bacterial groups at the class level in subjects aged 1-3 years. Bacilli, Bacteroidia, Erysipelotrichia, and Negativicutes were significantly different between HAQ groups, but only Bacilli and Negativicutes had significant pairwise differences (fig 4a). Bacilli and Negativicutes relative abundances were significantly lower in high HAQ and high middle HAQ infants compared to low HAQ and low middle HAQ infants. When comparing diet clusters, we found significant differences in Bacilli, Gammaproteobacteria, and Negativicutes relative abundances (fig 4b). Significant pairwise differences were observed in Negativicutes: Diet clusters 1 (corn dominant) and 3 (wheat dominant) had significantly higher relative abundance relative to diet cluster 2 (diverse cereal intake). Using age as the predictor variable, all classes were significantly different except for Clostridia, but only two pairwise comparisons were significant (fig 4c). Verrucomicrobia relative abundances were higher in the month 24-26 cohort compared to the month 12-14 cohort, and Erysipelotrichia relative abundances were higher in the month 18-20 cohort than the month 24-26 cohort.

**Figure 4.**
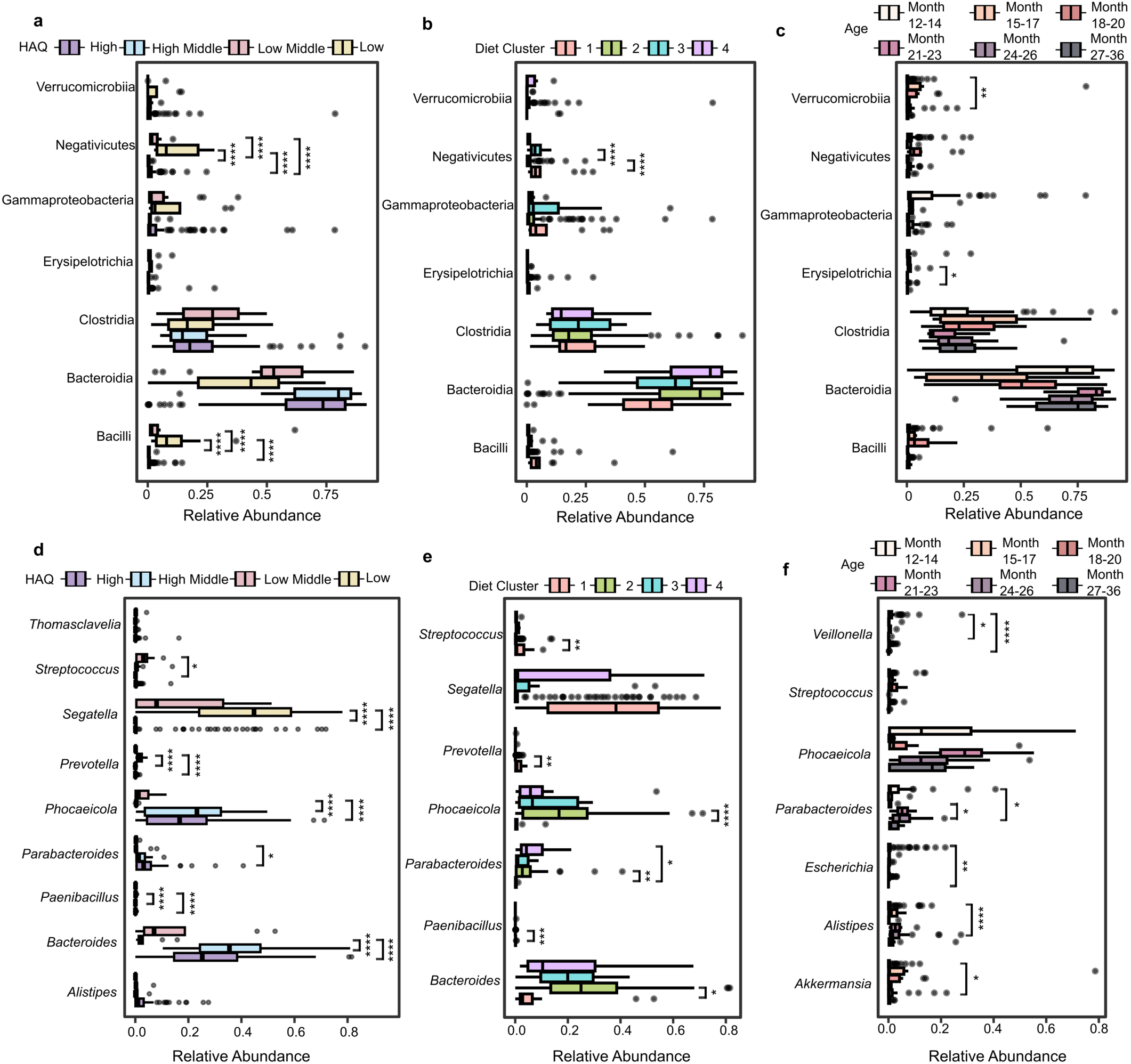
Healthcare access and quality is a robust predictor of taxon differences in infants aged 1-3 years. (a) Top 7 most abundant classes of bacteria grouped by HAQ. (b) Top 7 most abundant classes of bacteria grouped by diet cluster. (c) Top 7 most abundant classes of bacteria grouped by age cohort. (d) Significantly different genera within Bacilli, Bacteroidia, Erysipelotrichia, and Negativicutes according to kruskal wallis p =< 0.05 grouped by HAQ. (e) Significantly different genera within Bacilli and Bacteroidia according to Kruskal wallis p=< 0.05 grouped by diet cluster. (f) Significantly different genera within Bacilli, Bacteroidia, Erysipelotrichia, Gammaproteobacteria, Negativicutes, and Verrucomicrobia according to Kruskal-Wallis p=<0.05 grouped by age cohort. Brackets with asterisks denote significant pairwise comparisons according to a Dunns post hoc test. * p=< 0.05, ** p=<0.01, *** p=<0.005, **** p=<0.0001. High HAQ n = 132, high middle HAQ n = 10, low middle HAQ n = 8, low HAQ n = 17. Diet cluster 1 n = 17, diet cluster 2 n = 135, diet cluster 3 n = 11, diet cluster 4 n = 7. First age cohort = 72, second age cohort = 6, third age cohort = 10, fourth age cohort = 8, fifth age cohort = 57, sixth age cohort = 17.

Next, we explored the top 10 most abundant genera among classes that were significantly different between HAQ groups, age cohorts, or diet clusters. 9 of these genera were significantly different across HAQ groups: *Alistipes*, *Bacteroides*, *Paenibacillus*, *Parabacteroides*, *Phocaeicola*, *Prevotella*, *Segatella*, *Streptococcus*, and *Thomasclaviella* (fig 4d). Significant pairwise differences were found in seven genera. High HAQ and low HAQ, and high middle HAQ and low HAQ groups had significantly different relative abundances of *Bacteroides*, *Paenibacillus*, *Parabacteroides*, *Prevotella*, *Phocaeicola*, and *Segatella*. High and high middle HAQ cohorts had higher *Bacteroides*, *Parabacteroides*, and *Phocaeicola* relative abundances, and low HAQ cohorts had higher *Prevotella* and *Segatella* abundances. Differences in *Bacteroides*, *Prevotella*, and *Segatella* abundances have been observed across lifestyle cohorts^16^; however, our analysis is the first to show that host environment explains this variation independent of diet. *Streptococcus* relative abundance was elevated in low middle HAQ infants compared to high middle HAQ infants. We found 7 significantly different genera between diet clusters: *Bacteroides*, *Paenibacillus*, *Parabacteroides*, *Phocaeicola*, *Prevotella*, *Segatella*, and *Streptococcus* (fig 4e). Diet cluster 2 (diverse cereal intake) had significantly higher relative abundances of *Bacteroides*, *Phocaeicola*, *Prevotella*, and *Streptococcus* compared to diet cluster 1 (corn dominant). Both diet cluster 2 and diet cluster 4 (wheat dominant) had significantly higher levels of *Parabacteroides* than diet cluster 1, whereas diet cluster 1 had significantly higher levels of *Streptococcus* than diet cluster 2. Many of these genera are comprised of fiber degrading bacteria that have preferences for specific glycans found in fruits and cereals^29^, therefore, we believe these differences could be explained by the distinct fruit and cereal consumption patterns that delineate the diet clusters (fig 2e, 2f, extended data fig 1). *Segatella* also degrade fiber^30^; yet there were no significant pairwise differences for *Segatella* relative abundance between diet clusters, suggesting environment has a larger impact on *Segatella* colonization. 7 genera were significantly different between age cohorts: *Akkermansia*, *Alistipes*, *Escherichia*, *Parabacteroides*, *Phocaeicola*, *Streptococcus*, and *Veillonella* (fig 4f). The month 24-26 cohort had significantly higher levels of *Akkermansia*, and *Alistipes* compared to the month 12-14 cohort. *Parabacteroides* relative abundance was elevated in the month 24-26 cohort compared to the month 18-20 and month 12-24 cohorts. *Escherichia* relative abundances were elevated in the month 12-14 cohort compared to the month 27-36 cohort and *Veillonella* levels were higher in the month 12-14 cohort relative to the month 21-24 and month 27-36 cohorts. Differences in relative abundances between age cohorts were smaller than differences observed across HAQ groups and diet clusters, indicating that age dependent changes on community composition are more subtle during the transition from infancy to early childhood. We observed more significant differences of taxonomic abundances between HAQ groups than diet clusters or age cohorts. Together with our finding that HAQ was the best predictor of infant microbiota variation, these findings indicate that the host environment with respect to hygiene and healthcare access is a key determinant of gut microbiota development at the infancy-early childhood interface.

### metaGLOBES uncovers universal and low HAQ specific bacterial pathway clusters

Because HAQ is a strong predictor of functional capacity in early life, we next tested if bacterial metabolic pathways identified in metaGLOBES functional profiling dataset naturally collate according to HAQ groups. To accomplish this, we performed hierarchical clustering on abundances of significantly different pathways across HAQ groups, which resulted in 4 pathway clusters (fig 5a). Clusters 3 and 4 were moderately abundant in high, high middle, and low middle HAQ groups and highly abundant in low HAQ groups. Cluster 2, highlighted in violet (fig 5a), was the only cluster that was highly abundant across all infants, and implies there is a universal functional scaffold in the gut microbiota at the infancy-early childhood interface. Cluster 1 was comprised of pathways that are absent or low abundance in high, high middle, and low middle HAQ groups and somewhat abundant in the low HAQ group. Our unsupervised clustering approach revealed that pathway abundances collate according to HAQ groups, further implying that HAQ is a strong predictor of microbiota functional capacity and that infants from low HAQ communities have a distinct functional pattern.

**Figure 5.**
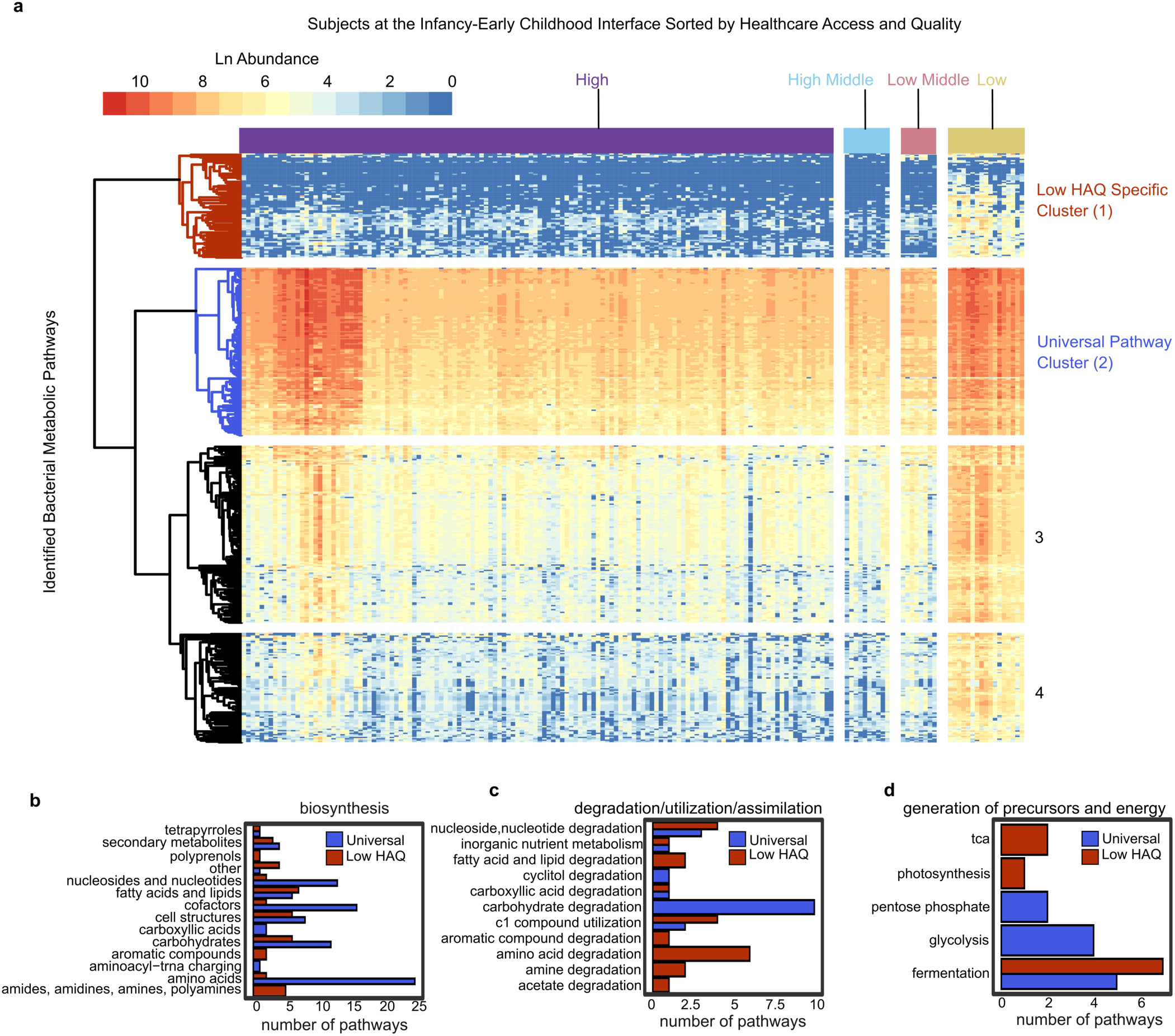
Clustering reveals shared and unique pathway clusters in infants. (a) A heatmap of natural log transformed, identified bacterial gene pathways summed across taxa that were significant by a Kruskal-Wallis, q value < 0.05. The Dendrogram on the y axis was derived using hierarchical clustering. (b) number of pathways within biosynthesis gene ontologies that were observed in the low HAQ specific cluster or the universal cluster. (c) number of pathways within degradation/utilization/assimilation ontologies that were observed in the low HAQ specific cluster or the universal cluster. (d) number of pathways within generation of precursor metabolites and energy gene ontologies that were observed in the low HAQ specific cluster or the universal cluster. MetaCyc ontologies were used for this analysis. High HAQ n = 132, high middle HAQ n = 10, low middle HAQ n = 8, low HAQ n = 17.

Following pathway clustering, we compared pathways in the universal and low HAQ specific clusters by using MetaCyc pathway ontology metadata^31^. Many pathways in the universal cluster were associated with biosynthesis (fig 5b). Amino acid and cofactor biosynthesis were the two most abundant ontologies in the universal cluster, whereas polyamine and aromatic compound biosynthesis ontologies were restricted to the low HAQ specific cluster. Many low HAQ specific pathways fell under the degradation, utilization, and assimilation MetaCyc ontology (fig 5c), including pathways encoding functions for amine degradation, amino acid degradation, aromatic compound degradation, acetate degradation, and fatty acid and lipid degradation. Carbohydrate degradation genes were all within the universal cluster. The generation of precursor metabolites and energy ontology accounted for many pathways in both clusters, glycolysis genes were found in the universal cluster, but the low HAQ specific cluster had more genes associated with fermentation and the citric acid cycle (fig 5d).

These findings further confirm that host environment is a strong predictor of gut microbiota functional capacity during the infancy-early childhood interface. Our analysis found a low HAQ specific pathway cluster that is mostly comprised of amino acid, lipid, and aromatic compound metabolism, expanding on earlier results that discovered non-industrialized human microbiomes harbor unique metabolic functions^27,32^. Moreover, we uncovered a universal pathway cluster shared across infants from broad environments that can be leveraged for future infant gut microbiome studies.

### High and low HAQ infants have differential pathogen prevalence and distinct gut metabolic environments

Communicable disease incidence is a defining criterion of HAQ and low HAQ communities have higher rates of bacterial infections than high HAQ communities^20^. Recent studies have also shown that asymptomatic pathogen carriage is common in infants^13,33–36^. Considering these findings in concert with our results exhibiting that HAQ is a key determinant of infant microbiota variation, we hypothesized that there are differences in pathogen abundance across HAQ groups.

We subset metaGLOBES community composition dataset to 4 representative countries to investigate this question: USA and Norway for high HAQ, and Ethiopia and Tanzania for low HAQ. Two pathogens were prevalent in these samples, *Clostridioides difficile* and *Campyobacter spp*. *Campylobacter spp* was significantly more abundant in low HAQ infants (fig 6b) and we found large differences in pathogen prevalence between HAQ groups. 81.8% of high HAQ infants had *C. difficile* compared to 64.7% of low HAQ infants, and 70.5% of low HAQ infants had *Campylobacter* compared to only 20.4% of high HAQ infants.

**Figure 6.**
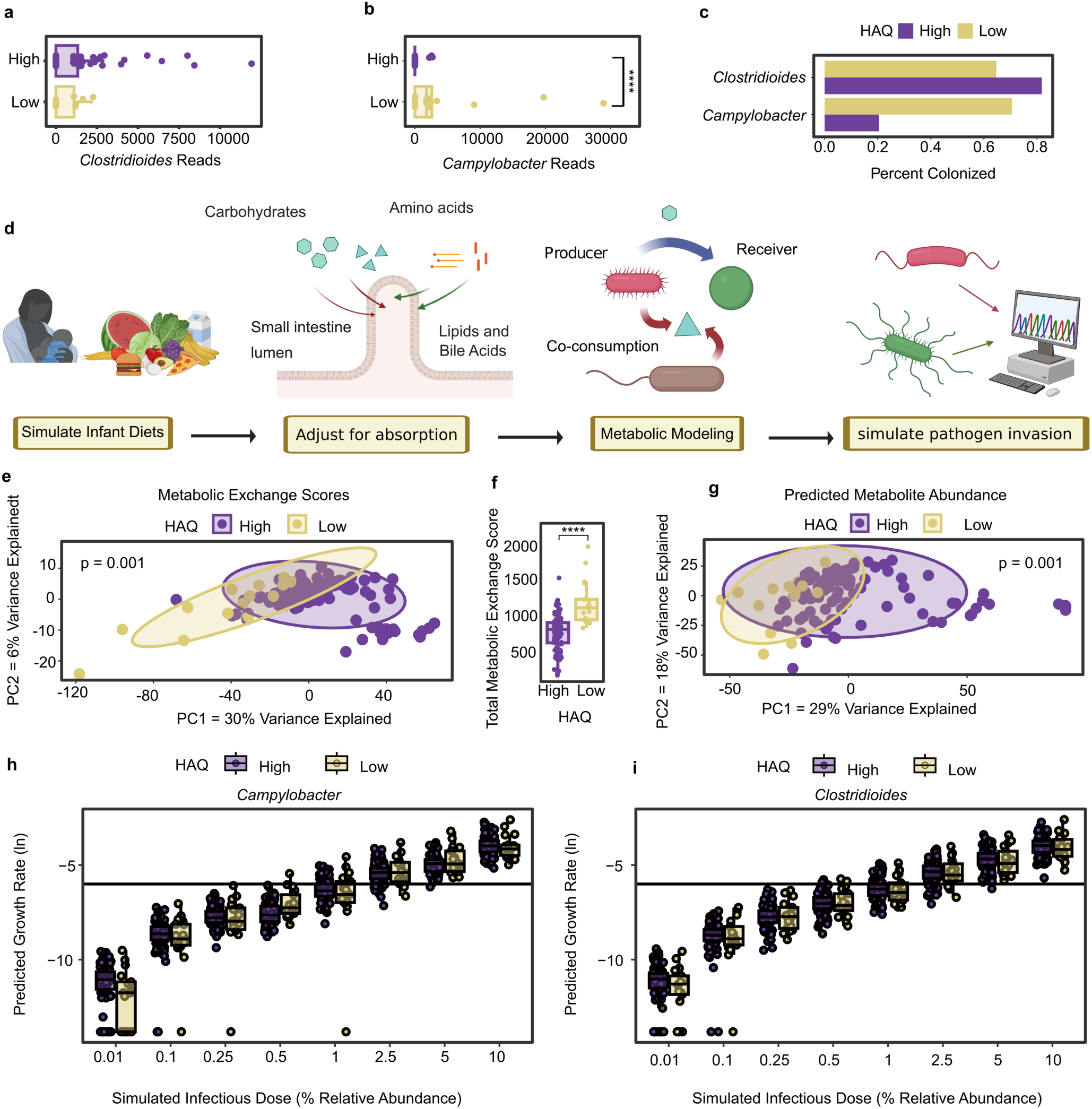
Microbial community-scale metabolic modeling predicts different gut metabolic environments between low and high healthcare access and quality infants, but equivalent pathogen susceptibility. (a) Box and whiskers plot of *Clostridioides* reads in high (n = 101) and low (n = 17) HAQ infants. (b) Box and whiskers plot of *Campylobacter* reads in high (n = 101) and low (n = 17) HAQ infants. p = 1.04*10^−11^, Wilcoxon rank sum test. (c) Bar Chart displaying the percent of infants with *Clostridioides spp*. or *Campylobacter spp*. reads above an abundance threshold of 0.03% relative abundance. (d) Flow chart describing the workflows for generating metagenome scale metabolic models and in silico invasion assays for *Clostridioides* and *Campylobacter*. (e) Principal component analysis of metabolic exchange scores. p = 0.001, PERMANOVA. (f) Box and whiskers plot of summed metabolic exchange scores in each sample. p = 4.24*10^−7^, Wilcoxon rank sum test. (g) Principal component analysis of predicted metabolite abundances remaining after bacterial metabolism in the gut environment. P = 0.001, PERMANOVA. (h) Box and whiskers plot of predicted ln *Campylobacter* growth rates in high vs low HAQ infants across multiple simulated infectious doses. The dashed line is the threshold for positive growth. (i) Box and whiskers plot of predicted ln *Clostridioides* growth rates in high vs low HAQ infants across multiple simulated infectious doses. The horizontal line is the threshold for positive growth (log(growth rate) = –6).

Considering the large variation between high and low HAQ microbiomes, we reasoned that differential pathogen prevalence results from distinct gut metabolic environments contributing to variable colonization resistance across HAQ groups. To test this hypothesis, we used *in silico* invasion assays. These invasion assays harness microbial community-scale metabolic models (MCMMs) to approximate the gut environment to predict whether a bacterium can colonize a host ^37,38^ (fig 6d). First, we built genus-level MCMMs using the software tool MICOM to assess if there were differences in the metabolic environment between HAQ groups^39^. Most samples had found abundance fractions higher than 70%, ensuring a high-quality output (extended data fig 3). PCA of metabolic exchange scores established that low and high HAQ infants have significantly different bacterial metabolic networks (fig 6e), and low HAQ infants had higher total metabolic exchange scores than high HAQ infants, indicating that low HAQ infant microbiomes are more cooperative (fig 6f). Many amino acids and lipids were predicted to be more frequently exchanged between bacteria in low HAQ microbiomes compared to high HAQ microbiomes, including glutamine, methionine, proline, 7-ketodeoxychollic acid, and propionate (extend data fig 4).

PCA and PERMANOVA on predicted metabolite abundances revealed significant differences between low and high HAQ infants, implying gut metabolic environments are different across HAQ groups at the infancy-early childhood interface. Fermentation products that impact the host and microbiota^40–42^ had positive net fluxes including propionate, succinate, and butyrate (extended data fig 5). Propionate and succinate were predicted to be higher in the low HAQ group while butyrate was predicted to be higher in the high HAQ group. Most amino acids had zero or net negative fluxes except for D-alanine and L-alanine which were both higher in low HAQ infants. Short chain fatty acids contribute to colonization resistance against *C. difficile*^43,44^, conversely, fermentation products support *Campylobacter* growth as carbon sources^45,46^. Accordingly, differences in *C. difficile* and *Campylobacter* prevalence across HAQ cohorts could result from variation in the metabolic environment of the gut.

### High and low HAQ infants are equivalently susceptible to pathogen colonization

To probe whether distinct metabolic environments contribute to differential pathogen prevalence, we performed *in silico* invasion assays by simulating different infectious doses of *Campylobacter* and *Clostridioides* in our metabolic models (fig 6d). Surprisingly, we observed equivalent susceptibility to pathogen colonization. All subjects tested were predicted to be susceptible to *Campylobacter* (fig 6h) and *Clostridioides* (fig 6i) colonization at higher simulated infectious doses, suggesting that there are no intrinsic microbial community features that prevent pathogen colonization in infants from divergent HAQs.

We determined that HAQ groups have different predicted bacterial metabolic networks and metabolic environments; nevertheless, there were no differences between HAQ groups in predicted susceptibility to *Clostridioides* and *Campylobacter* colonization. Asymptomatic *Campylobacter* colonization has been documented in infants from low HAQ countries^35,36,47^ where *Campylobacter* is commonly found in the environment^33,48^, whereas *C. difficile* is prevalent in infants from high HAQ countries^13^ where *C. difficile* is widespread on surfaces in healthcare settings^49–51^. In concert with our results, this suggests that exposure could be the key driver of differential pathogen prevalence across populations in early life.

## Discussion

Previous early life gut microbiota research was constrained by bias towards high income populations, and the lack of dietary data enforced the usage of broad variables that contain multiple latent factors including diet and environmental exposure. Our global archive of healthy infant gut metagenomic data, metaGLOBES, contains data on diet, age, and the host environment in terms of hygiene and access to healthcare, allowing independent assessment of how these factors shape the gut microbiota in early life. Using metaGLOBES, we identified healthcare access and quality (HAQ), our proxy variable for the host environment, as the most important factor shaping the gut microbiota at the infancy-early childhood interface.

Our sample sizes from low, low middle, and middle HAQ infants, and infants older than 1 year, are relatively small, thereby limiting the scope of claims we can make from this study alone. Moreover, HAQ does not delineate between human-to-human and environment-to-human transmission. Additional infant samples need to be collected outside of high-income countries to reduce bias, alongside samples from the infant’s environment and social contacts to create better proxy variables for environment. metaGLOBES provides an exciting springboard to incorporate these new data and facilitate meta-analyses that drive the field of infant gut microbiota research forward.

Despite these limitations, our work suggests that host environment impacts the gut microbiota at the infancy-early childhood interface more than diet or age. Recent studies leveraging comparative genomics indicate that human-to-human and environmental transmission, defined as the transmission of microbes from the external environment, impact infant microbiota succession. The microTOUCH-baby study longitudinally tracked the microbiomes 43 infants attending daycare and strain transmission between infants, implicating human-to-human transmission as an important factor shaping the infant microbiota^52^. Surface to infant pathogen transmission within hospital environments has been extensively confirmed^51,53,54^, and a recent study used high throughput comparative genomics to demonstrate that transmission of *Staphylococcus aureus* strains is common within hospital neonatal intensive care units, consequently establishing that the built environment exerts a strong effect on our microbial species pool^55^. These findings, taken together with our results, demonstrate that the host’s environment is a key determinant of microbiota succession in early life.

Environment driven alterations to the gut microbiota could have important consequences for the host. We found that low and high HAQ infants have distinct gut metabolic environments characterized by differences in the abundance of metabolites known to affect host development. Moreover, we demonstrated that pathogen colonization potential is similar across HAQ groups in early life, yet HAQ groups have differential pathogen prevalence. *Campylobacter* was prevalent in low HAQ infants. Conversely, only *C. difficile* was prevalent in high HAQ infants. All infants were predicted to be susceptible to colonization by both pathogens despite different metabolic environments, suggesting that environmental exposure is the key determinant of pathogen colonization at the infancy-early childhood interface. Previous work established that exposure to *C. difficile* toxin in early life induces metabolic reprogramming of the colonic epithelium that endures throughout adulthood^13^. Prevailing hypotheses suggest changes to our microbiota resulting from the environment are responsible for impaired immunological development and increased incidence of allergic diseases. The hygiene hypothesis and old friends hypothesis posit that shifts in sanitation, lifestyle, and built environments disrupted the microbial species pool that humans co-evolved with, consequently altering host development and contributing to increased rates of allergic and metabolic diseases^56,57^. Although these hypotheses are not definitively proven, our work attests that infants from low HAQ environments have distinct predicted metabolic environments, and high and low HAQ infants are exposed to different pathogens that we may not have co-evolved with. These differences in the gut microbiota at the infancy-early childhood interface could alter development trajectories across populations.

metaGLOBES provides a powerful blueprint for conducting infant gut microbiome research. Our analysis using metaGLOBES upends assumptions of gut microbiota succession in early life by identifying environment as a key determinant over diet or age and supports a developing paradigm in which environmental exposure drives variation of the infant gut microbiota, thereby shaping host development and long-term health trajectories.

## Materials and Methods

### Data curation and processing

Open-source data were curated from NCBI based on the following criteria: metadata on age, no diagnosed health issues, and no antibiotic prescriptions. Following curation, the raw sequencing reads were processed using sunbeam v4.5^58^. For decontamination of host reads, reference genome hg38 on the UCSC genome browser was used. Read counts were then generated using Kraken 2 with the 2024 80 gb database. Functional profiling was performed using humann3.9^59^ with default parameters, and we used MetaCyc ontology metadata to group pathways by ontology^31^. For quantification of dietary intake, we used MEDI v1.0.0^22^. Samples with fewer than 5 million reads were discarded for MEDI analysis. To assign healthcare access and quality scores to infant samples, we used the sociodemographic index from the 2019 global burden of disease study^20^. We assigned HAQ by geographic location to account for differences between urban vs rural populations. To bin 1–3-year-old infants by age, we grouped infants into 3-month cohorts according to data from a separate study suggesting that the gut microbiota can predict infant age within 3-month windows^21^. For the last age bin, we grouped infants between months 27 and 36 because of sample size constraints.

Prior to statistical analysis, taxonomic sequencing reads were filtered according to prevalence using the R package phyloseq v3.23^60^. Reads not belonging to bacteria were filtered out, and any remaining phyla that were in fewer than 10 samples were discarded. This resulted in 11 remaining bacterial phyla: Actinomycetota, Bacillota, Bacteroidota, Campylobacterota, Chlamydiota, Fusobacteriota, Mycoplasmatota, Pseudomonadota, Spirochaetota, Thermodesulfobacteriota, and Verrucomicrobiota. Samples that had fewer than 1 million reads were also discarded. Reads were then rarefied to even depth across samples using rng seed 123 to a depth of 1045575 reads.

## Construction of simulated infant diets

All simulated diets were set to approximately 1000 calories. For infants in the US and Norway, we constructed a simulated diet with ingredients by gram based off the American academy of pediatrics sample diet for an infant between 12 and 24 months of age. For the Tanzanian diet, we used available literature to select common supplementary solid foods in infants aged between 12 and 24 months^61,62^. For the Ethiopian diet, we used the available literature to select common supplementary solid foods in infants aged between 12 and 24 months^33^. To determine the ingredient composition of prepared dishes, we calculated ingredient amount by gram using food composition tables from the nutrition source resource hosted by the Harvard T.H. Chan school of public health and then normalized them according to the portion size listed in the children food portion database. Each diet’s ingredients were then input into virtual metabolic human’s diet designer tool to generate metabolite fluxes^63^. Metabolite fluxes were then edited to account for the human gut environment using code available in the micom/dev github repository. In brief, fluxes that match to metabolites in the Recon3 human model^64^ are reduced by 80 percent to account for small intestinal absorption of nutrients. Host supplied nutrients including primary bile acids, fiber, and oxygen are then manually added. To ensure the medium supports growth, we used the complete_db_medium function in MICOM with default parameters. After completing the growth medium, we then validated it for each respective infant population using the check_db_medium function. Food ingredients by gram for each simulated diet are available in supplementary table 2, and completed input fluxes used in microbial community metabolic models are available in supplementary tables 3, 4, and 5.

## Statistical analysis

All analysis was performed in R v4.4.2^65^ and visualization was performed using the package ggplot2 v4.0.0^66^. R packages used for statistics and machine learning include base, stats, cluster, and vegan v2.7^67^. For all group comparisons of infants by HAQ across datasets Wilcoxon rank sum tests or Kruskal-Wallis with Dunns post hoc test were performed. P values were adjusted to account for false discovery rate using the Holm-Bonferroni method. Boxplots were generated using ggplot2. Quantiles for the class and genus boxplots in fig 4 can be found in supplementary tables 6 and 7.

For principal component analysis, data were transformed using the function log(1+x) prior to computing a euclidean distance matrix using the dist function. The one exception were metabolite exchange data, which were transformed by the cubic root because of negative flux values. Principal components were then computed using the function prcomp. For rectangular plots, the axes were scaled according to eigenvalues to better represent each principal component’s contribution to variance explained in the dataset. Stat ellipses were computed to a 95% multivariate t distribution confidence interval using ggplot2. PERMANOVA analysis was performed using the adonis2 function from vegan with default parameters.

The gut microbiota is comprised of hundreds to thousands of taxa, thus, community composition and functional profiling data from metaGLOBES needed to be deconvoluted to implement our statistical model (fig 2a.). We chose to use principal component analysis (PCA) because it can compress thousands of variables into a smaller number of components. We then used principal components 1 and 2 in our generalized linear models using the glm function in base r. We used an intercept of 0, so the reference for each predictor variable was the grand mean. Our readout of variable importance was coefficient magnitude. To calculate coefficient magnitude, variable coefficients were extracted from each model and then summed. A larger coefficient magnitude indicates that the variable is more important.

To perform hierarchical clustering of infant dietary intake, the relative abundance of all foods by Wikipedia id was summed across samples, and the top 10 abundant foods were used in clustering analysis. A euclidean distance matrix was computed using the dist function, and complete-linkage hierarchical clustering was performed using the hclust function. Iterative clustering was then performed by sequentially removing samples which were outliers that would group with no other samples at any selected k value. This was done until a mean silhouette score of 0.6326 was achieved with k = 4 clusters and a total of 170 samples.

For hierarchical clustering of pathway abundances generated by HUMAnN v3.9^59^, pathway abundances were first summed across all taxa within each sample. Then, a Kruskal wallis test was performed, and p values were adjusted using the function p.adjust with the holm method. Significant pathways were then transformed by the natural log, and Euclidean distance was calculated using the dist function. Complete-linkage hierarchical clustering was performed using the hclust function. Pathways in the heatmap dendrogram and corresponding MetaCyc ontologies can be found in supplementary table 8.

### Microbial community-scale metabolic models and *in silico* invasion assays

Metabolic models and *in silico* invasion assays were performed using phyloseq filtered and rarefied read counts as input. MICOM v0.37.1^39^ was used to generate genus level metagenome scale metabolic models for 1–3-year-old infants from the United States, Norway, Tanzania, and Ethiopia. Genera that had less than 0.03% relative abundance were removed from the abundance table prior to running the models. Fluxes from the simulated diets were used as the growth medium. A tradeoff value of 0.5 was the most stringent value in which each taxon in all the samples could grow and was used for all the models. KEGG compound brite hierarchies were used to annotate metabolite classes. Predicted growth rates, bacterial interactions, summarized bacterial interactions, metabolic exchange scores, and net metabolite fluxes were generated and used in analysis. Quantiles for significantly different MES and metabolite exchanges can be found in supplementary tables 9 and 10.

To perform *in silico* invasion assays, we followed the existing protocol for *Clostridioides difficile*^37^. *Clostridioides* and *Campylobacter* reads were replaced across all samples with simulated infectious doses of 0.01%, 0.1%, 0.25%, 0.5%, 1%, 2.5%, 5%, and 10% relative abundance. Genus level metagenome scale metabolic models were then performed, and growth rates were calculated. Growth rates were natural log transformed and a growth threshold of 1/e^6^ was chosen.

## Data Availability

The metaGLOBES R package is available and can be installed from the Github repository at https://github.com/connor-reid-tiffany/metaGLOBES. All datasets in metaGLOBES, including those used in this paper’s analysis, can be found on the Zenodo repository at https://doi.org/10.5281/zenodo.22709562. metaGLOBES datasets can also be downloaded directly into system memory using the R package. Raw sequencing data can be found using the NCBI Bioproject accession numbers in supplementary table 1.

## Supporting information

261203_Tiffany.etal.metaGLOBES_supplementary_tables

## Acknowledgments

We thank the Zackular laboratory, Center for Microbial Medicine, the PennCHOP Microbiome Program, and the microbiology community at Penn and CHOP for critical feedback. This work was supported by the National Institutes of Health (NIH) grant R35GM138369 (JPZ), Burroughs Wellcome Fund Investigators in the Pathogenesis of Infectious Disease Award 1356736 (JPZ), and the Center for Microbial Medicine at the Children’s Hospital of Philadelphia. SMG and AVC were supported by the NIH National Institute of Diabetes and Digestive and Kidney Diseases grant R01DK133468 (SMG).

---

**Extended data figure 1.**
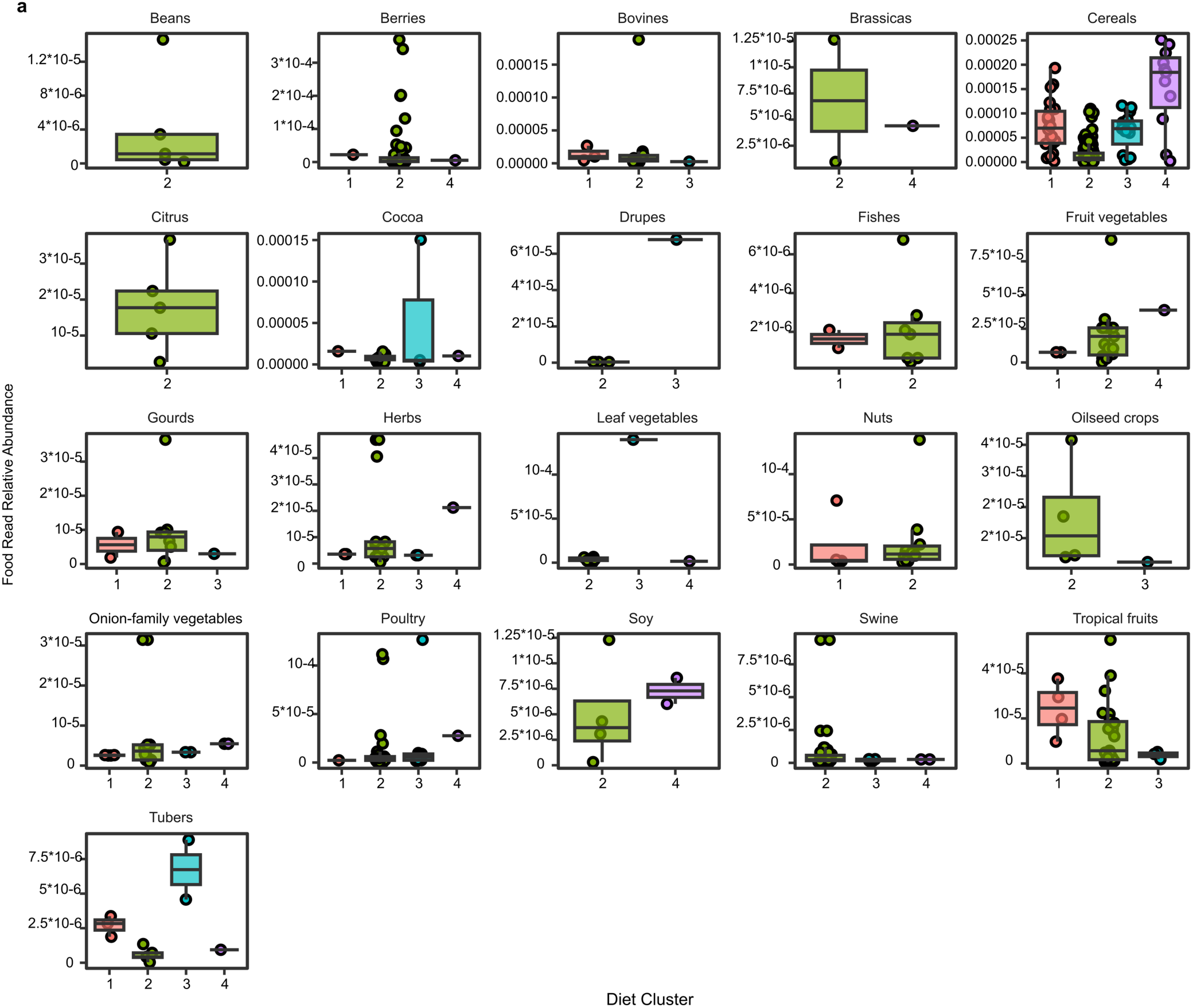
metaGLOBES analysis determines global variation in dietary intake of infants aged 1-3. (a) Box and whiskers plots of food relative abundances. Diet cluster 1 n = 17, diet cluster 2 n = 135, diet cluster 3 n = 11, diet cluster 4 n = 7.

**Extended data figure 2.**
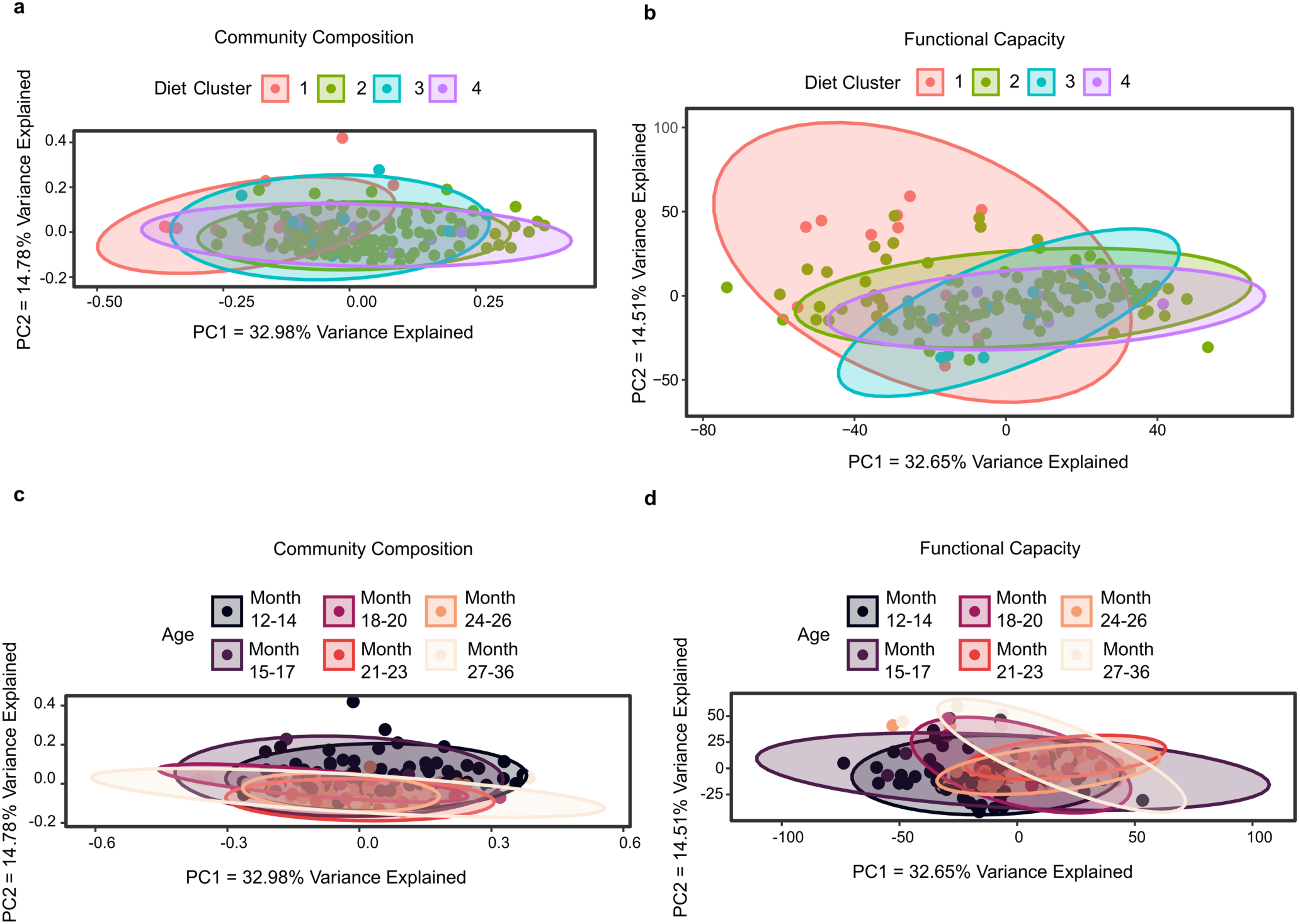
Age and diet are worse predictors of infant gut microbiome variation in infants aged 1-3 than healthcare access and quality. (a) Principal component analysis of taxonomic read counts of infants aged 1-3, n= 170. Points and ellipses are colored by diet cluster p = 0.512 for PC1 and p = 0.01 for PC2 derived from a generalized linear model using the framework shown in Fig 2 a. (b) Principal component analysis of identified bacterial gene pathway read counts summed across taxa of infants aged 1-3, n= 170. Points and ellipses are colored by diet cluster. P = 0.519 for PC1 and p = 0.12 for PC2 derived from a generalized linear model using the framework shown in Fig 2 a. (c) Principal component analysis of taxonomic read counts of infants aged 1-3, n= 170. Points and ellipses are colored by age bin, p = 0.02 for PC1 and p = 2.57*10^−12^ for PC2 derived from a generalized linear model using the framework shown in Fig 2 a. (d) Principal component analysis of identified bacterial gene pathway read counts summed across taxa of infants aged 1-3, n= 170. Points and ellipses are colored by age bin p = 1.26*10^−9^ for PC1 and p = 0.00054 for PC2 derived from a generalized linear model using the framework shown in Fig 2 a. Diet cluster 1 n = 17, diet cluster 2 n = 135, diet cluster 3 n = 11, diet cluster 4 n = 7. First age cohort = 72, second age cohort = 6, third age cohort = 10, fourth age cohort = 8, fifth age cohort = 57, sixth age cohort = 17.

**Extended data figure 3.**
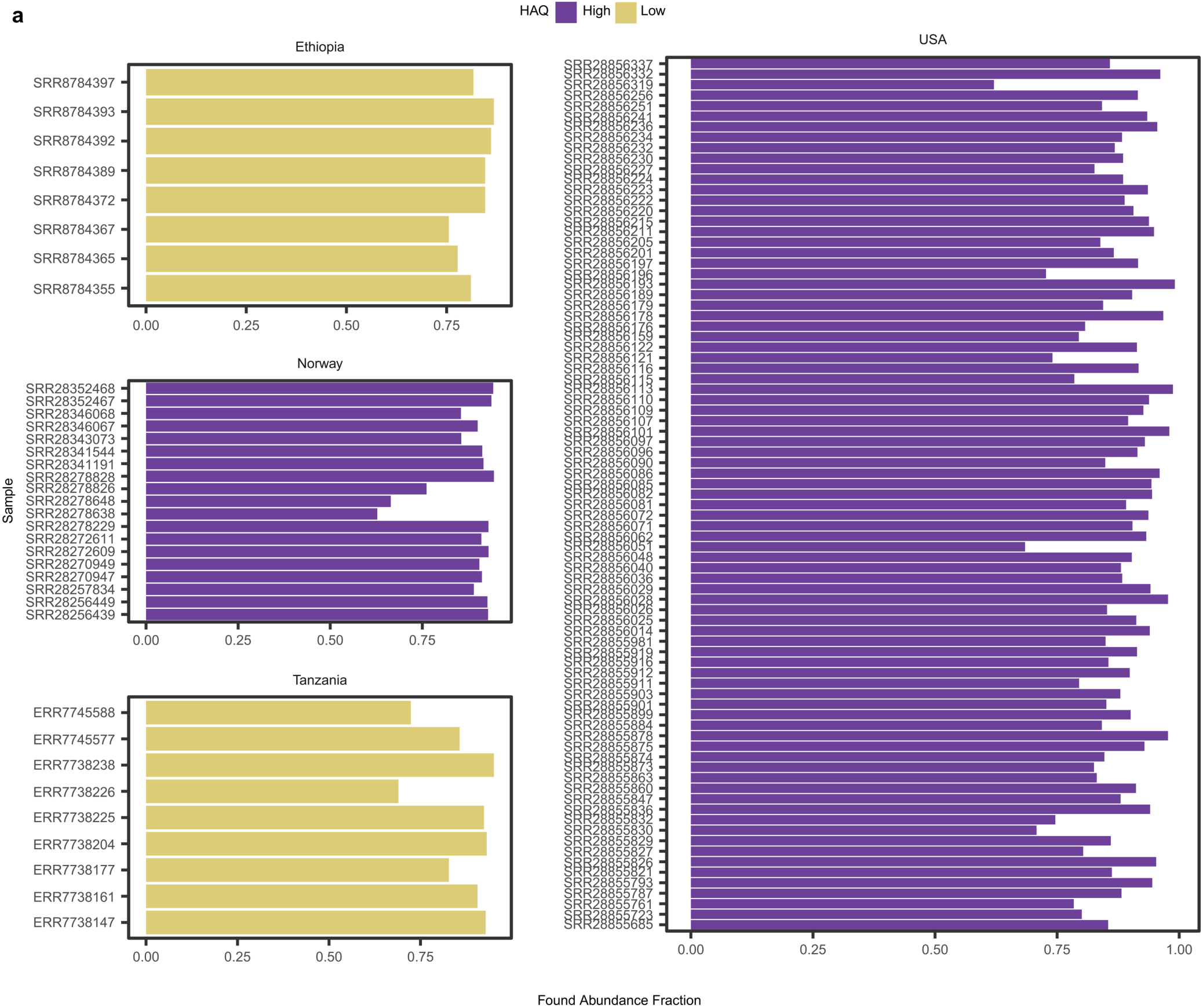
Database-mapped abundance fractions for genera in each subjects’ microbial community-scale metabolic model. (a) Bar charts showing the found abundance fractions in each infant sample, colored by healthcare access and quality scores. High HAQ n = 101 and Low HAQ n = 17.

**Extended data figure 4.**
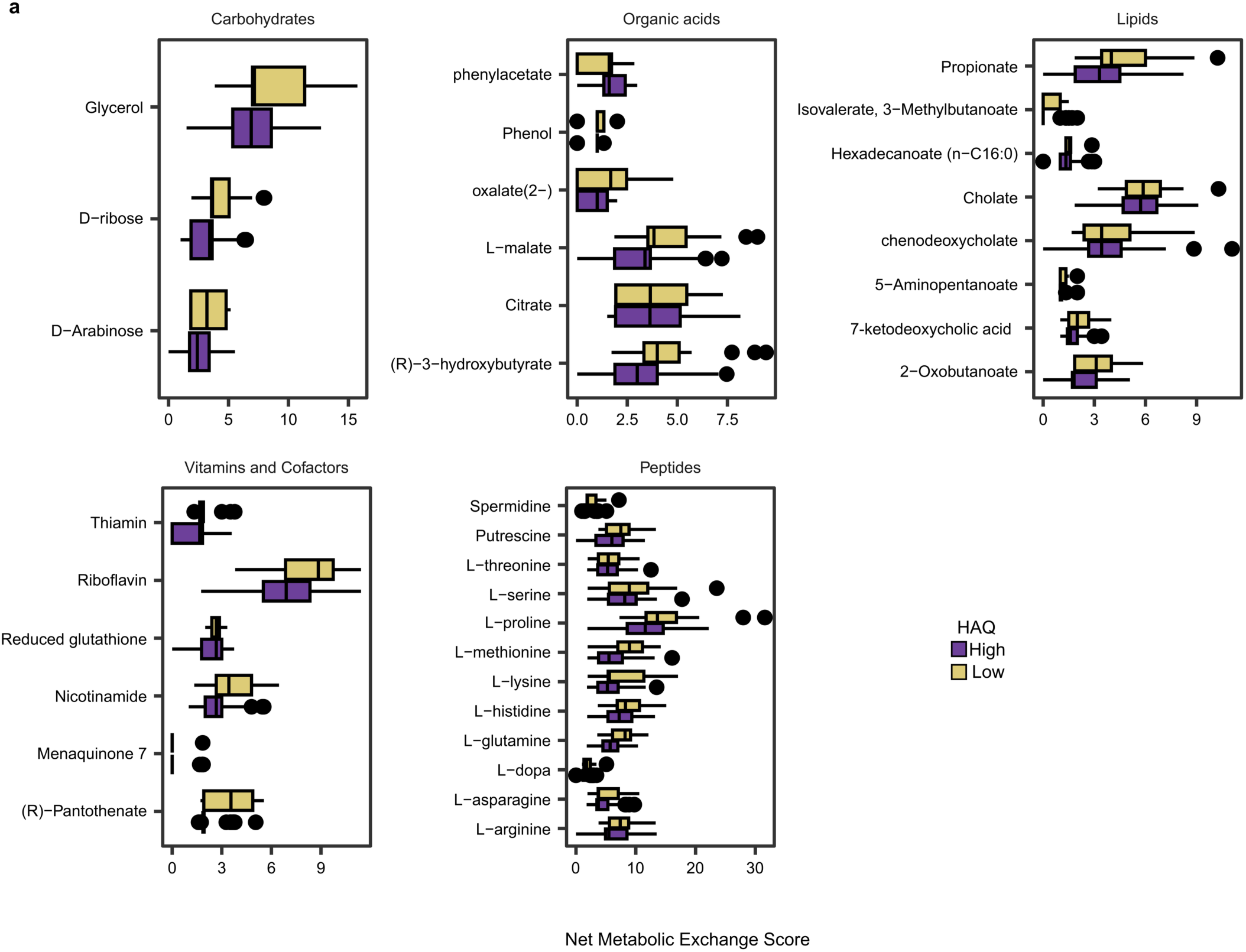
Microbial community-scale metabolic modeling reveals different metabolite exchange networks in microbiomes across healthcare access and quality cohorts. (a) Box and whiskers plots of metabolites with significantly different net metabolic exchange scores between high and low HAQ infants aged 1-3 years. Metabolites are organized according to KEGG compound brite hierarchies. All p values were calculated using a Wilcoxon rank sum test and are < 0.05. High HAQ n = 101 and Low HAQ n = 17.

**Extended data figure 5.**
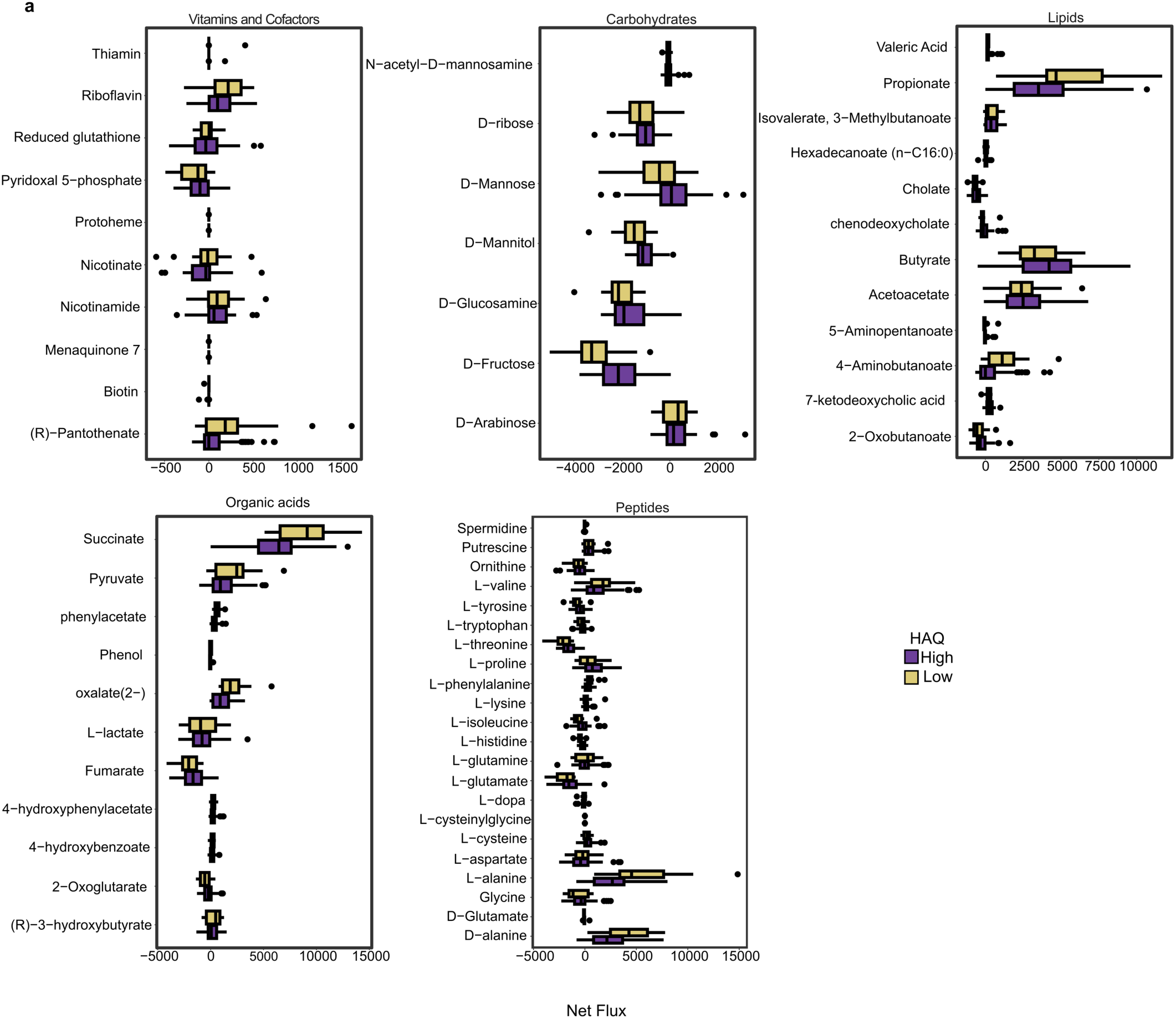
Microbial community-scale metabolic modeling reveals different predicted metabolite abundances in the colon across healthcare access and quality cohorts. (a) Box and whiskers plots of metabolites with significantly different net metabolite fluxes between high and low HAQ infants aged 1-3 years. Metabolites are organized according to KEGG compound brite hierarchies. All p values were calculated using a Wilcoxon rank sum test and are < 0.05. High HAQ n = 101 and Low HAQ n = 17.

